# Amygdala-targeted *Fto* overexpression in male Wistar rats: voluntary ethanol drinking, open-field behavior, and taste preference

**DOI:** 10.64898/2026.12.09.772531

**Authors:** Mochen Cui, Yaozhu Leng, Arun Asok, Philippe A. Melas

## Abstract

**Introduction:** Human genetic association studies have implicated the fat mass and obesity-associated (*FTO*) locus in problematic alcohol use. However, whether *FTO* expression in specific brain regions influences alcohol-related behaviors remains unclear.

**Methods:** Behavioral testing included 17 male Wistar rats that received bilateral stereotaxic injections targeting the central amygdala with recombinant AAV2/9 vectors expressing rat *Fto* and EGFP (AAV-*Fto*, n = 8) or EGFP alone (controls, n = 9). Rats underwent open-field testing and two-bottle taste tests with saccharin and quinine, followed by 20 sessions of intermittent access to 20% ethanol (IA20E), 40 days of abstinence, and nine post-abstinence IA20E sessions.

**Results:** AAV-Fto rats spent significantly more time in the open-field center, without differences in distance traveled, and consumed less saccharin solution. No significant overall group effects or group-by-session interactions were detected for ethanol preference or intake. However, exploratory comparisons of individual slopes identified divergent post-abstinence ethanol-preference and intake trajectories, with negative mean slopes in AAV-Fto rats and positive mean slopes in controls. Pre-abstinence slopes did not differ between groups.

**Conclusion:** Amygdala-targeted *Fto* overexpression altered open-field exploration and saccharin consumption without a detectable overall effect on voluntary ethanol drinking. Exploratory findings suggest that *Fto* overexpression may influence renewed drinking trajectories following abstinence, warranting further investigation.

## 1. Introduction

Human genome-wide association studies have linked the fat mass and obesity-associated (*FTO*) locus to various alcohol-related phenotypes, including alcohol consumption (Evangelou et al., 2019; Kranzler et al., 2019), problematic alcohol use (Zhou et al., 2020), and alcohol use disorder (Kranzler et al., 2019). The *FTO* gene encodes an RNA demethylase that acts on several modified nucleotides, including N⁶-methyladenosine (m⁶A) and N⁶,2′-O-dimethyladenosine (m⁶Am), and can thereby influence RNA processing and stability (Jia et al., 2011; Mauer et al., 2017; Wei et al., 2018). In our previous human work, we also found an association between the *FTO* locus and neuroticism (Cai et al., 2024); a finding that was recently replicated in an independent cohort (Kurrikoff et al., 2026). Neuroticism is an anxiety-related personality trait linked to substance use (Turiano et al., 2012), and our mediation analyses suggested that the association between *FTO* and problematic alcohol use could be mediated by this trait (Cai et al., 2024). Collectively, these human findings consistently implicate the *FTO* locus in problematic alcohol use, but do not establish whether the gene itself influences drinking-related behaviors or where in the brain it might act. In the present study, we focused on the central amygdala (CeA) given its role in alcohol drinking (de Guglielmo et al., 2016; Domi et al., 2021). We performed CeA-targeted *Fto* overexpression in male Wistar rats, and assessed open-field behavior, taste preference, and voluntary alcohol intake using the intermittent-access 20% ethanol (IA20E) two-bottle-choice paradigm (Simms et al., 2008).

## 2. Materials and Methods

### 2.1 Animals

Eighteen male Wistar rats, aged 6-8 weeks (Cat #102, Charles River, Wilmington, MA, USA), were individually housed in Polysulfone IVC cages within a climate-controlled room. The room operated on a 12-hour reversed light/dark cycle (7:00 a.m.-7:00 p.m.). Before the experiments, all animals were given at least one week to acclimate to the individual housing conditions and handling procedures. Standard rodent chow and water were provided ad libitum. Body weight was recorded in grams before AAV administration (D0) and at regular intervals throughout the study. All experiments were approved by the Institutional Animal Care and Use Committee at Cyagen Biosciences (GACU23-SY122) and conducted in accordance with applicable regulations.

### 2.2 Vector construction

The transfer plasmid AAV9-CMV-EGFP (DG02, Cyagen Biosciences, Santa Clara, CA, USA) was generated in-house using a backbone template associated with the AAV9-CMV-EGFP product (Cat. No. AAVRN-10006, Cyagen) and was used to produce the AAV-EGFP control vector. It contained a CMV enhancer/promoter, a human β-globin intron, a Kozak sequence upstream of EGFP, and a human growth hormone polyadenylation signal. The modified plasmid AAV9-CMV>Kozak-Rat *Fto* CDS[NM_001039713.1]/3xFLAG/P2A/EGFP was engineered from the AAV9-CMV-EGFP template by incorporating the rat *Fto* cDNA sequence. This modification was achieved through EcoRI digestion followed by Gibson assembly using synthesized fragments that included the Kozak sequence, rat *Fto* cDNA (NM_001039713.1), a 3×FLAG tag, and the P2A sequence, with overlaps of 15 base pairs downstream and 20 base pairs upstream of the cleavage site. The resulting cassette encoded rat FTO with a C-terminal 3×FLAG tag, followed by P2A and EGFP. Bacterial cells were then transformed with the assembled plasmid, and colonies were selected for Sanger sequencing. Human embryonic kidney (HEK) 293T cells were cultured in DMEM (Cat. No. 11965092, Thermo Fisher Scientific, Waltham, MA, USA) supplemented with 10% fetal bovine serum (Cat. No. A5670701, Thermo Fisher Scientific) and 1% penicillin–streptomycin (Cat. No. 15140122, Thermo Fisher Scientific) until they reached 80% confluence. The cells were co-transfected with the AAV9 packaging plasmid, the corresponding transfer plasmid, and an adenoviral helper plasmid using Lipofectamine 2000 (Cat. No. 11668500, Thermo Fisher Scientific), following the manufacturer’s instructions. For both vectors, the genomes flanked by AAV2 inverted terminal repeats (ITRs) were packaged in AAV9 capsids to generate the recombinant AAV2/9 vectors AAV-EGFP and AAV-*Fto*. After a 72-h incubation, the culture medium containing viral particles was collected, centrifuged at 500 × g to pellet cell debris, and passed through a 0.45-µm filter. The viral particles were purified by iodixanol gradient ultracentrifugation, and vector genome titers were determined by SYBR Green qPCR. The ITR primer sequences were 5′-GGAACCCCTAGTGATGGAGTT-3′ (F) and 5′-CGGCCTCAGTGAGCGA-3′ (R). The viral stocks were aliquoted and stored at -80 °C until use.

### 2.3 Stereotactic injections

Rats were anesthetized via intramuscular (IM) injection of Zoletil 50 (tiletamine/zolazepam, 5mg/kg) combined with xylazine hydrochloride (10mg/kg), and analgesia was provided via intraperitoneal (IP) injection of tolfenamic acid (4mg/kg). All rats underwent bilateral intracerebral stereotactic injections targeting the central amygdala (CeA) at one site per hemisphere. Stereotaxic coordinates were based on the rat brain atlas (Paxinos and Watson, 2005): 2.3 mm posterior to bregma (AP -2.3 mm), 4.0 mm lateral to the midline on each side (ML ±4.0 mm), and 8.2 mm below the dura mater. A stereotaxic apparatus (RWD, Shenzhen, China) was used for the injections. Rats received either an AAV2/9 vector expressing rat *Fto* and EGFP (AAV-*Fto* group; n = 9) or an AAV2/9 control vector expressing EGFP alone (AAV-EGFP group; n = 9). Both vectors were administered at a final concentration of 1 × 10¹³ genome copies/mL. The injection volume was 2.5 µL per hemisphere (5 µL per rat), corresponding to a total dose of 5 × 10¹⁰ vector genomes per rat, and the infusion rate was 0.25 µL/min. The needle was left in place for 10 min after each infusion before withdrawal. Postoperatively, rats were monitored during recovery. Of the 18 rats, one animal in the AAV-*Fto* group died before behavioral testing. The remaining 17 animals (AAV-*Fto*, n = 8; AAV-EGFP, n = 9) underwent the behavioral protocols described below.

### 2.4 Open-field test

Three weeks post-AAV injection, the rats were subjected to an Open-Field Test (OFT) (Cat #XR-XZ301, Shanghai Xinruan Information Technology Co., Ltd, Shanghai, China). Prior to the experiment, rats were acclimated to the testing environment for 60 minutes, during which the experimental setting was kept idle. Following the acclimation period, each rat was placed in the same corner of the open-field apparatus and allowed to explore freely for a duration of 10 minutes. Behavior was recorded using overhead cameras. Total distance traveled, average speed, and center-zone time were quantified automatically using VisuTrack Rodent Behavior Analysis Software (Shanghai Xinruan Information Technology Co., Ltd). Supported stances were counted automatically, whereas unsupported rearing events were counted manually by observers blinded to group assignment. Fecal boli were also counted. Upon completion of the test, rats were returned to their home cages. The apparatus was cleaned with 75% ethanol between animals.

### 2.5 Taste preference

One week after the open-field test, rats were offered a two-bottle choice between tap water and either quinine or saccharin solution, based on the taste-preference procedure described by Sinclair et al. (Sinclair et al., 1992). Fluids were provided in 100-ml graduated Richter tubes secured to the front of each cage. Initially, the animals were exposed to quinine (25 mg/L, Cat #HY-D0143, MedChemExpress LLC, Monmouth Junction, NJ, USA) for a duration of 4 days. Subsequently, they were tested with saccharin (1000 mg/L, Cat # HY-Y0272, MedChemExpress LLC) for 6 days. Between tests, the bottles were replaced, and the positions of the water and tastant bottles were switched for half the animals to limit side bias. Daily preference (%) was calculated as 100 × tastant-solution intake divided by the sum of tastant-solution and water intake. For between-group comparisons, daily preference values were averaged within each animal across the test days for each tastant. Only water was available for two weeks after completion of the taste tests.

### 2.6 Intermittent-access 20% ethanol two-bottle-choice drinking paradigm

Voluntary ethanol drinking was assessed using the intermittent-access 20% ethanol (IA20E) two-bottle-choice paradigm according to Simms *et al*. (Simms et al., 2008). Testing began two weeks after completion of the taste-preference tests. In brief, rats received concurrent access to ethanol solution and drinking water during three 24-h sessions per week, beginning on Mondays, Wednesdays, and Fridays. The ethanol solution was prepared by mixing one volume of absolute ethanol (Cat. No. 1009835000, Sigma-Aldrich, Burlington, MA, USA) with four volumes of distilled water. Only water was available between ethanol sessions. The initial phase comprised 20 drinking sessions over 45 days, followed by 40 days of water-only abstinence and nine post-abstinence drinking sessions on the same schedule. Bottles were weighed before and after each 24-h session. Bottle-weight losses were converted to estimated volumes by dividing by 1.00 g/mL for water and 0.958 g/mL for the ethanol solution. Ethanol intake (g/kg/24 h) was calculated as [ethanol-solution volume (mL) × 0.20 × 0.789 g/mL]/body weight (kg). Total-fluid intake was the sum of the ethanol-solution and water volumes. Ethanol preference (%) was calculated as 100 × ethanol-solution volume/total-fluid volume. Water and total-fluid intake were expressed as mL/24 h.

### 2.7 Fluorescence imaging

Following the drinking paradigms, the left hemisphere was freshly extracted from euthanized rats and immediately immersed in 10% neutral buffered formalin (NBF) (Cat #HT501320-9.5L, Sigma-Aldrich) for over 24 hours. Following fixation, the target area of the tissue was trimmed to create a flat surface. The trimmed tissue block was then placed in a 10% sucrose solution at 4°C for dehydration. Once the tissue block settled, it was transferred to a 20% sucrose solution at 4°C for further dehydration. After settling, the tissue block was subsequently transferred to a 30% sucrose solution at 4°C for final dehydration. The dehydrated tissue was then retrieved, and excess surface moisture was absorbed with filter paper. The tissue was then placed cut-side down in an embedding mold, and optimal cutting temperature (OCT) embedding medium (Cat #4583, Sakura Finetek USA, Inc., Torrance, CA, USA) was added, ensuring no bubbles were introduced. The embedding mold was frozen at -20°C for 30 minutes and then stored at -80°C. Before sectioning, the OCT embedding block was removed from -80°C and equilibrated in the cryostat chamber for 30 minutes. Following the equilibrium, blocks were cut into 10 μm cryosections and placed onto microscopic slides (Fisherbrand Superfrost Plus Microscope Slides, Cat#12-550-15, Fisher scientific, Waltham, MA, USA). After sectioning, a pre-prepared DAPI mount solution (Cat #P36971, Thermo Fisher Scientific Inc) was applied to the sections and incubated at room temperature in the dark for 5-10 minutes. The sections were then imaged using an Olympus BX53 fluorescence microscope (Evident Corp., Tokyo, Japan).

### 2.8 RNA isolation and quantitative reverse transcription PCR

To assess *Fto* overexpression following AAV injection, three coronal brain slices were prepared at 1-mm intervals within the region spanning 1-4 mm posterior to bregma, using the rat brain atlas as a guide (Paxinos and Watson, 2005). Tissue from the right CeA region was collected using a 2-mm biopsy punch (Cat. No. BP-20F, KAI Medical, Seki, Japan), snap-frozen in liquid nitrogen, and stored at -80 °C. The frozen tissue was mechanically homogenized using zirconia beads in 2-mL grinding tubes containing TRIGene Reagent (Cat. No. P118-05, GenStar). Total RNA was isolated according to the manufacturer’s instructions and RNA concentration was measured using a Micro Drop ultra-trace spectrophotometer (Bio-DL, Shanghai, China). RNA was reverse transcribed to complementary DNA (cDNA) using the StarScript III All-in-one RT Mix with gDNA Remover kit according to the manufacturer’s instructions. *Fto* expression was measured using a CFX96 Touch Real-Time PCR Detection System (Bio-Rad) and 2× RealStar Fast SYBR qPCR Mix (Cat. No. A301-10, GenStar). The primer sequences (5′-3′) were: *Fto* forward, GGAGCGGGAAGCTAAGAAACT; *Fto* reverse, GACCTCTTTGTGCAGCTCCT; *Gapdh* forward, TTGTGCAGTGCCAGCCTC; and *Gapdh* reverse, TGAACTTGCCGTGGGTAGAG. Reactions were run in technical triplicate, and Ct values were averaged for each gene within each animal. *Fto* expression was normalized to *Gapdh* and calculated using the 2^-ΔΔCt method (Livak and Schmittgen, 2001).

### 2.9 Western blotting

To analyze the overexpression of the FTO protein from the AAV, a portion of the right CeA tissue was lysed by a mechanical homogenizer in 2 mL grinding tubes containing 1x RIPA lysis buffer (Cat #9806, Cell Signaling Technology, Inc. Danvers, MA, USA) supplemented with Protease/Phosphatase Inhibitor Cocktail (Cat #5872, Cell Signaling Technology, Inc.) using 5-mm diameter zirconia beads. The supernatant was then extracted and mixed with a loading buffer (Cat # 7722S, Cell Signaling Technology, Inc.). Total protein concentration was measured using the Pierce BCA Protein Assay Kit (Cat #23225, Thermo Fisher Scientific Inc) with unloaded samples. For electrophoresis, samples (20µg per well) were loaded on 4%-12% sodium dodecyl sulfate-polyacrylamide gels (Cat #NP0336BOX, Thermo Fisher Scientific Inc) and then proteins were transferred to PVDF membranes (Cat #88518, Thermo Fisher Scientific Inc). The transferred membrane was then placed in an incubation chamber containing tris buffered solution with 0.1% Tween 20 (TBST) (Cat #28360, Thermo Fisher Scientific Inc) and briefly rinsed. Subsequently, the membranes were blocked using 5 ml of 5% non-fat milk (non-fat powdered milk Cat #P0216-300g, Beyotime, ShangHai, China) on a shaker at room temperature for 30 minutes. Primary antibodies (FTO Polyclonal antibody, Cat #27226-1-AP, Proteintech, Rosemont, IL, USA; and GAPDH Polyclonal antibody, Cat #10494-1-AP, Proteintech) were diluted in blocking buffer and incubated overnight on a shaker at 4°C. The membranes were then washed three times with TBST and incubated with the secondary antibody (HRP-conjugated Goat Anti-Rabbit IgG(H+L), Cat #SA00001-2, Proteintech) at room temperature on a shaker. Finally, the membranes were developed with the BeyoECL Star (Cat #P0018AM, Beyotime) and the chemiluminescence signal was acquired using the Bio-Rad Universal Hood II Gel Doc Imaging System (Bio-Rad, Hercules, CA, USA). Protein band intensities were quantified by densitometry using Image Lab software (Bio-Rad). For each animal, FTO band intensity was normalized to the corresponding GAPDH signal, and the resulting FTO/GAPDH ratio was expressed relative to the mean of the AAV-EGFP controls, which was set to 1.

### 2.10 Statistical analyses

Data were screened for potential outliers using the ROUT method (Motulsky and Brown, 2006) with a threshold of Q = 1%. Identified observations are reported in the figure legends and were excluded from the primary analyses. Normality of non-repeated-measures outcomes was assessed within each group using the Shapiro-Wilk test. Based on these assessments, between-group comparisons were performed using two-tailed, unpaired Welch’s t-tests. Body-weight time-course data were analyzed using two-way repeated-measures ANOVA, with vector group as the between-animal factor and time as the within-animal factor. IA20E time-course data were analyzed using mixed-effects models fitted by restricted maximum likelihood (REML), with vector group, session and their interaction as fixed effects and animal as a random effect. To explore group differences in linear drinking trajectories, we conducted post hoc analyses using individual ordinary least-squares slopes as animal-level summary measures of repeated observations (Matthews et al., 1990). Slopes for ethanol intake and preference were estimated against drinking-session number, separately for the initial and post-abstinence periods, and were compared between vector groups using two-tailed, unpaired Welch’s t-tests. Sensitivity analyses, in which slopes were refitted with putative outliers retained, were conducted using exact two-tailed Mann-Whitney tests. Adjustments for multiple comparison testings were performed using the Bonferroni-Dunn correction. Statistical significance was defined as P < 0.05. Graphs show mean ± SEM unless otherwise specified. All statistical analyses were conducted using GraphPad Prism version 11 (GraphPad Software; Boston, MA, USA).

## 3. Results

### 3.1 Validation of FTO abundance and anatomical distribution

Following completion of the behavioral testings outlined in Figure 1, animals were euthanized and tissue from the right central amygdala (CeA) was collected for molecular analyses. Compared to controls, AAV-*Fto* animals showed significantly higher *Fto* transcript abundance (Welch’s t-test, t = 7.025, df = 7.009, P = 0.0002; Supplementary Figure 1A) and FTO protein abundance (Welch’s t-test, t = 2.195, df = 15.00, P = 0.0443; Supplementary Figure 1B). The left hemispheres were used to examine reporter distribution by direct EGFP fluorescence. Reporter signal was observed in the intended amygdala region, although its distribution and spread beyond the intended CeA target varied between animals (Supplementary Figure 2).

**Figure 1.**
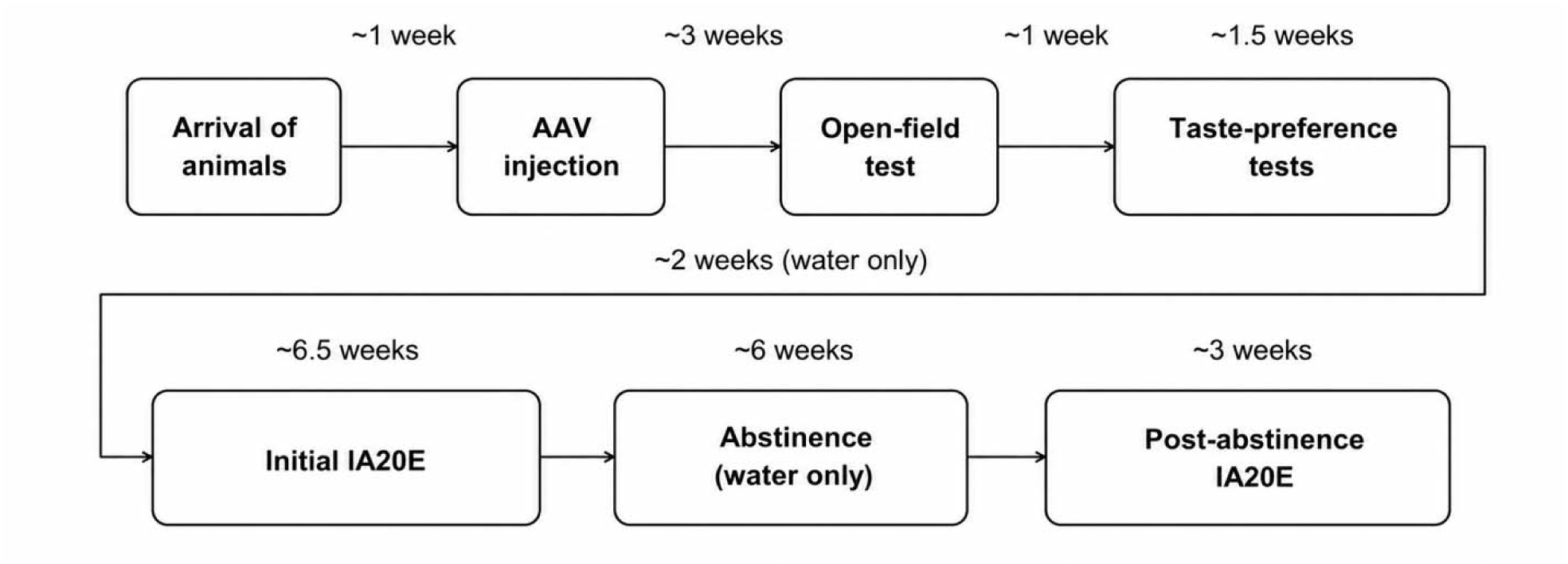
Schematic experimental timeline. Following acclimatization, male Wistar rats received bilateral injections targeting the central amygdala with recombinant AAV2/9 vectors expressing rat *Fto* and EGFP (AAV-*Fto*) or EGFP alone (AAV-EGFP). Behavioral testing included eight AAV-*Fto* and nine AAV-EGFP rats. The 10-min open-field test was conducted three weeks after injection. One week later, two-bottle taste-preference testing began with quinine (25 mg/L; 4 days), followed by saccharin (1,000 mg/L; 6 days), each offered alongside water. After two weeks with water only, rats underwent intermittent access to 20% ethanol (IA20E), comprising 20 initial drinking sessions over 45 days, 40 days of water-only abstinence, and nine post-abstinence drinking sessions. During both drinking phases, 24-h sessions with access to ethanol solution and water began on Mondays, Wednesdays, and Fridays, with only water available between sessions. The schematic was created with generative AI assistance and reviewed by the authors.

### 3.2 Amygdala *Fto* overexpression did not affect body weight

Body weight increased over the course of the experiment in both groups (two-way repeated-measures ANOVA with Geisser-Greenhouse correction; effect of time: F(1.36, 20.40)=360.7, P<0.0001), without significant overall effect of vector group (F(1, 15)=0.6430, P=0.4351) or vector group × time interaction (F(1.36, 20.40)=1.034, P=0.3458; Supplementary Figure 3A). Specifically, before AAV administration, AAV-*Fto* rats weighed 309.6±18.6 g and AAV-EGFP controls weighed 296.3±17.5 g (mean ± SD), with no significant difference between groups (Welch’s t-test, t(14.50)=1.512, P=0.1519; Supplementary Figure 3B). At the final recorded weighing, the corresponding weights were 646.9±61.6 and 673.3±48.3 g (Welch’s t-test, t(13.27)=0.9752, P=0.3469; Supplementary Figure 3C). Absolute weight gain was 337.3±55.2 g in AAV-*Fto* rats and 377.0±60.1 g in controls and likewise did not differ significantly (Welch’s t-test, t(14.98)=1.420, P=0.1762; Supplementary Figure 3D).

### 3.3 Amygdala *Fto* overexpression increased open-field center time

In the open-field test, AAV-*Fto* animals spent significantly more time in the center than AAV-EGFP controls (mean: 27.03 versus 8.92 s; two-tailed Welch’s t-test, t(11.01) = 3.39, unadjusted P = 0.0061; Figure 2A). Total distance and average speed did not differ significantly between groups (Figures 2B, C). Counts of unsupported rearing were also higher in AAV-*Fto* animals than in controls (mean: 39.86 versus 29.78; two-tailed Welch’s t-test, t(9.27) = 2.80, unadjusted P = 0.0201; Figure 2D). No significant differences were detected in supported stances or fecal boli (Figures 2E, F). Following Bonferroni-Dunn correction across the six open-field outcomes, the difference in center time remained significant (adjusted P = 0.0366), whereas the difference in unsupported rearing did not (adjusted P = 0.1206).

**Figure 2.**
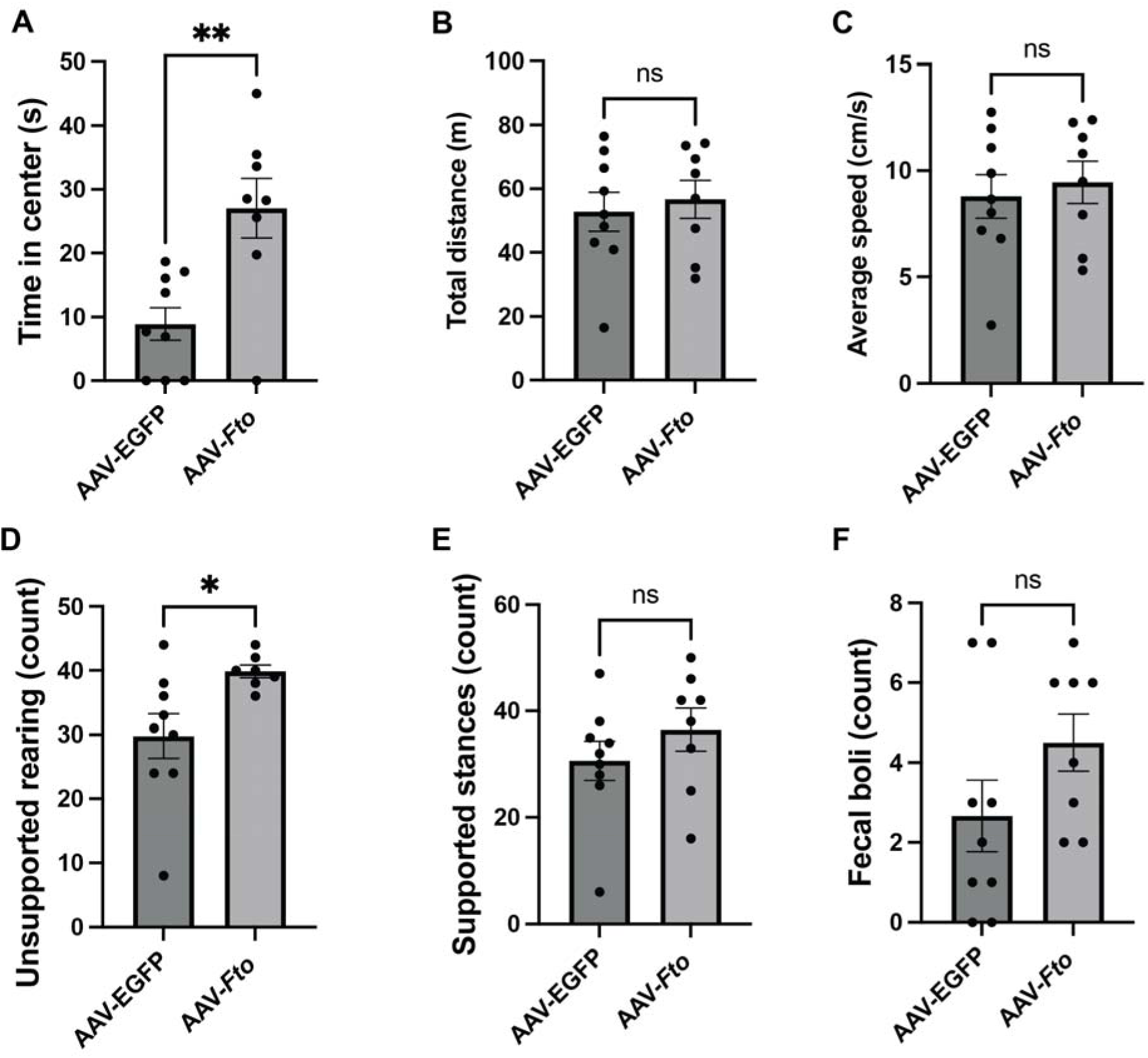
Amygdala *Fto* overexpression increases open-field center exploration. Behavior was assessed during a 10-min open-field test. Panels show **(A)** time spent in the center, **(B)** total distance travelled, **(C)** average speed, **(D)** unsupported rearing events, **(E)** supported stances and **(F)** fecal boli. Data are presented as mean ± SEM, with individual points representing animals. Sample sizes were n = 9 AAV-EGFP and n = 8 AAV-*Fto* in panels **A-C**, **E** and **F**, and n = 9 AAV-EGFP and n = 7 AAV-*Fto* in panel **D**, following exclusion of one AAV-*Fto* outlier. Group comparisons were performed using two-tailed unpaired Welch’s t-tests. Symbols indicate unadjusted P values: *P < 0.05; **P < 0.01; ns, not significant. Following Bonferroni-Dunn correction across the six outcomes, only the difference in center time remained significant (adjusted P = 0.0366).

### 3.4 Amygdala *Fto* overexpression reduced saccharin intake

AAV-*Fto* animals showed lower saccharin preference than AAV-EGFP controls (mean: 39.61 versus 55.01%; two-tailed Welch’s t-test, t(14.42) = 2.47, unadjusted P = 0.0268; Figure 3A). This was accompanied by lower saccharin-solution intake (mean: 25.82 versus 42.86 mL/24 h; two-tailed Welch’s t-test, t(13.73) = 3.06, unadjusted P = 0.0086; Figure 3B), whereas water intake during saccharin testing did not differ significantly between groups (P = 0.5427; Figure 3C). Total-fluid intake during saccharin testing was also lower in AAV-*Fto* animals (P = 0.0117; Supplementary Figure 4A). In contrast, quinine preference was higher in AAV-*Fto* animals (mean: 15.21 versus 12.48%; two-tailed Welch’s t-test, t(11.47) = 2.25, unadjusted P = 0.0453; Figure 3D), without significant differences in quinine-solution intake (P = 0.2900; Figure 3E), water intake (P = 0.1841; Figure 3F) or total-fluid intake during quinine testing (P = 0.2268; Supplementary Figure 4B). Following Bonferroni-Dunn correction across the four tastant outcomes, only the reduction in saccharin-solution intake remained significant (adjusted P = 0.0344).

**Figure 3.**
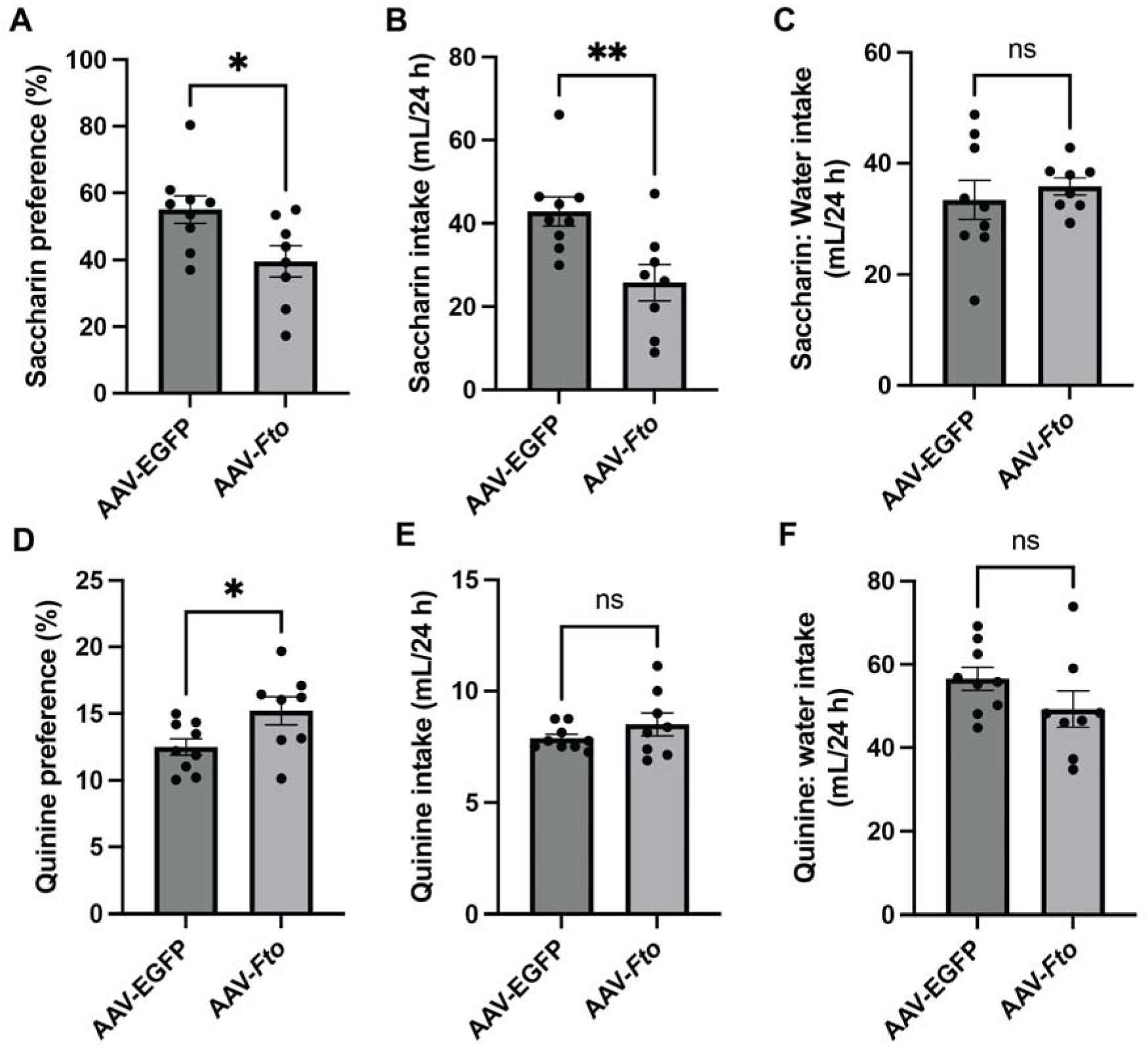
Amygdala *Fto* overexpression reduces saccharin intake. Saccharin (1000 mg/L) and quinine (25 mg/L) were assessed in separate two-bottle choice tests, with water available as the alternative fluid. Panels show **(A)** saccharin preference, **(B)** saccharin-solution intake, **(C)** water intake during saccharin testing, **(D)** quinine preference, **(E)** quinine-solution intake and **(F)** water intake during quinine testing. Each point represents one animal’s mean across six saccharin or four quinine test days. Intake is expressed as average daily consumption (mL/24 h). Bars show mean ± SEM; n = 9 AAV-EGFP and n = 8 AAV-*Fto*. No observations were excluded. Groups were compared using two-tailed unpaired Welch’s t-tests. Symbols indicate unadjusted P values: *P < 0.05; **P < 0.01; ns, not significant. Following Bonferroni-Dunn correction across the four preference and solution-intake outcomes, only the reduction in saccharin-solution intake remained significant (adjusted P = 0.0344).

### 3.5 Effects of amygdala *Fto* overexpression on ethanol drinking

Across the pre- and post-abstinence IA20E sessions, mixed-effects analysis revealed no significant overall effect of vector group on ethanol preference (REML with Geisser-Greenhouse correction; F(1, 15) = 0.0104, P = 0.9202) or vector group x session interaction (F(5.02, 73.36) = 0.7723, P = 0.5733; Figure 4A). Similarly, no significant overall group effects were detected for ethanol intake (P = 0.2064), water intake (P = 0.2665) or total-fluid intake (P = 0.0815), and none of these outcomes showed a significant vector group x session interaction (all P > 0.34; Supplementary Figures 5A-C). Pre-abstinence slopes did not differ significantly between groups for either ethanol preference (two-tailed Welch’s t-test, P = 0.5258; Figure 4B) or ethanol intake (two-tailed Welch’s t-test, P = 0.7385; Figure 4D). However, during post-abstinence drinking, ethanol-preference slopes were significantly lower in AAV-*Fto* animals than in controls, with negative and positive mean slopes, respectively (mean: -0.528 versus 0.586 percentage points/session; two-tailed Welch’s t-test, t(14.99) = 3.450, unadjusted P = 0.0036; Figure 4C). A corresponding difference was observed for ethanol-intake slopes (mean: -0.0688 versus 0.0833 g/kg/24 h per session; two-tailed Welch’s t-test, t(13.26) = 3.521, unadjusted P = 0.0037; Figure 4E). Following Bonferroni-Dunn correction across the four slope comparisons, both post-abstinence differences remained significant (adjusted P = 0.0144 for preference and P = 0.0148 for intake). Because two post-abstinence observations had been identified as outliers and excluded from the preceding analyses (see Figure 4 legend), we also performed sensitivity analyses in which the slopes were refitted with these observations retained: Mann-Whitney tests still yielded significant unadjusted P-values of 0.0274 and 0.0360 for ethanol preference and intake, respectively, but neither comparison remained significant after Bonferroni-Dunn correction across the two outcomes (adjusted P = 0.0548 and P = 0.0720, respectively).

**Figure 4.**
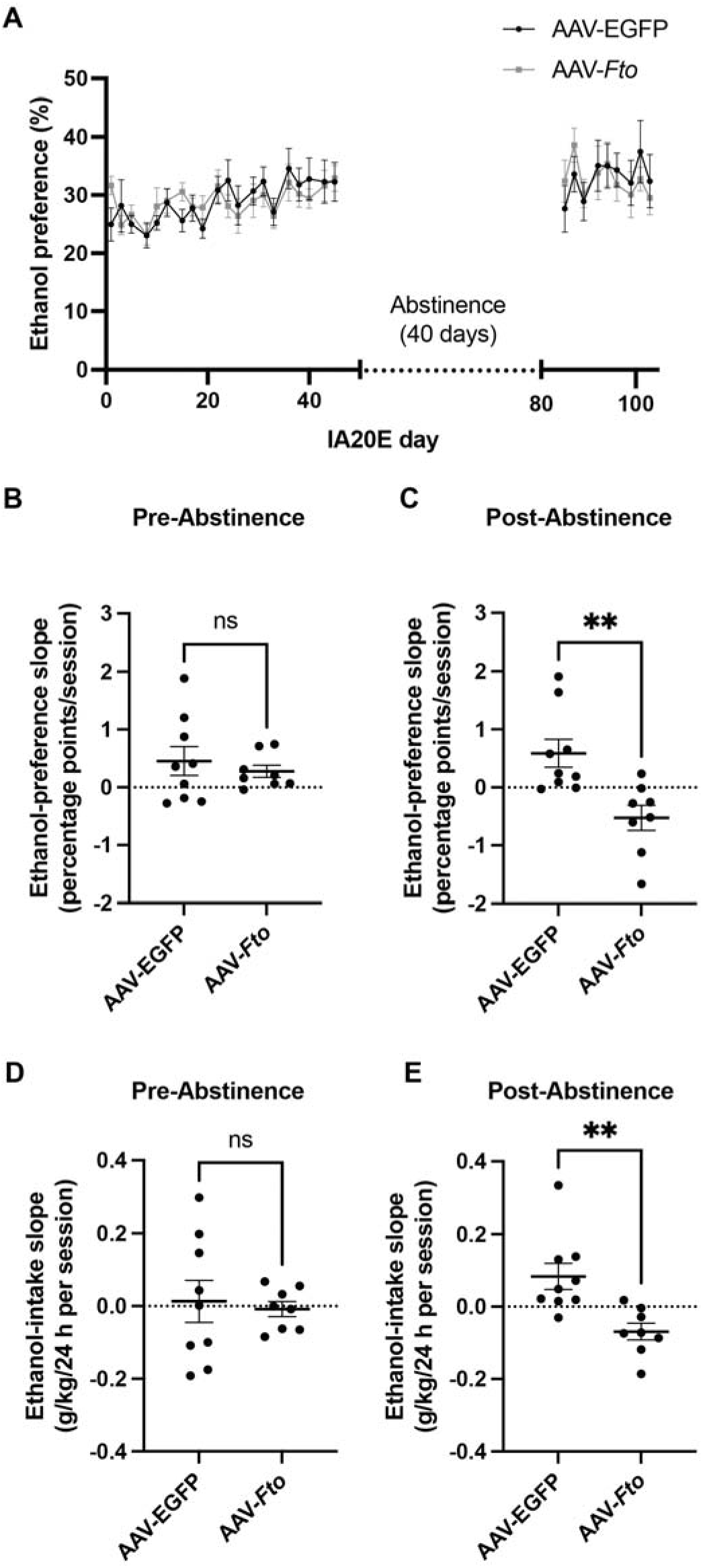
Voluntary ethanol intake following amygdala-targeted *Fto* overexpression. Animals underwent 20 sessions of intermittent access to 20% ethanol (IA20E), followed by a 40-day abstinence period and nine additional drinking sessions. Each session comprised 24-h access to ethanol solution and water. **(A)** Ethanol preference across the pre- and post-abstinence periods. Approximate days from the start of IA20E are shown, with the dotted x-axis segment indicating abstinence. **(B, C)** Individual ethanol-preference slopes before **(B)** and after **(C)** abstinence. **(D, E)** Corresponding ethanol-intake slopes before **(D)** and after **(E)** abstinence. Positive and negative slopes indicate increasing and decreasing preference or intake, respectively; dotted horizontal lines in **B-E** indicate zero slope. Data are presented as mean ± SEM. Each point in **B-E** represents one animal (AAV-EGFP, n = 9; AAV-*Fto*, n = 8). Potential outlier observations were identified using ROUT applied to total-fluid intake pooled across sessions and animals separately within each vector group: nine of 340 pre-abstinence observations (one AAV-EGFP and eight AAV-*Fto*) and two of 153 post-abstinence observations (both AAV-EGFP) were identified and excluded, together with the corresponding ethanol-intake and preference measurements (no animals were excluded). Time-course data were analyzed using a mixed-effects model and between-group comparisons of individual slopes used two-tailed Welch’s t-tests. Significance symbols indicate unadjusted P values: ** P < 0.01; ns, not significant. Following Bonferroni-Dunn correction across the four slope comparisons, post-abstinence differences remained significant for both ethanol preference (adjusted P = 0.0144) and ethanol intake (adjusted P = 0.0148).

## 4. Discussion

Human genetic studies have linked the *FTO* locus to problematic alcohol use (Kranzler et al., 2019; Zhou et al., 2020), but do not establish whether FTO itself influences drinking or where in the brain it might act. Therefore, we asked whether *Fto* overexpression targeting the central amygdala (CeA), a region implicated in alcohol intake (de Guglielmo et al., 2016; Domi et al., 2021), affects voluntary ethanol drinking in male Wistar rats. We also examined open-field behaviors and taste preference.

We found that AAV-*Fto* rats spent more time in the open-field center without changes in total distance traveled, a pattern consistent with reduced avoidance and putative anxiolytic-like effects (Tye et al., 2011). Indeed, AAV-*Fto* rats also showed more unsupported rearing, a stress-sensitive exploratory behavior that increases alongside other anxiolytic-like measures (Sturman et al., 2018), although only center time remained significant after correction for multiple testing. In line with our findings, Wang et al. observed greater center exploration after *Fto* overexpression in the anterior cingulate cortex of mice with neuropathic pain (Wang et al., 2022). By contrast, Engel et al. detected no change in anxiety-like behaviors after deleting *Fto* primarily in hippocampal excitatory neurons (Engel et al., 2018). Sun et al. reported increased open-field center time in mice lacking *Fto* (Sun et al., 2019); although this finding may reflect developmental or systemic effects of their constitutive *Fto* deletion model (Sun et al., 2019). Additional studies are thus warranted using complementary assays, such as the elevated plus maze (Pellow et al., 1985), to further test the hypothesis that amygdala-specific *Fto* expression governs anxiolytic effects.

To examine the effects of amygdala-targeted *Fto* overexpression on ethanol intake, we used the intermittent-access 20% ethanol two-bottle-choice paradigm (IA20E), an established model of voluntary drinking with good predictive validity (Simms et al., 2008). As in the study by Simms et al (Simms et al., 2008), we also included a 40-day abstinence period to examine how drinking evolved once alcohol access resumed, given evidence that alcohol-related adaptations in brain stress systems can persist into abstinence and influence subsequent intake (Vendruscolo et al., 2012). Although we detected no overall group differences in ethanol intake or preference, exploratory analyses of the post-abstinence sessions showed negative mean slopes for both outcomes in AAV-*Fto* rats and positive slopes in controls. This finding raises the possibility that the groups differed in their response to the abstinence period. A previous rat study using the IA20E model found that inactivating central amygdala neurons recruited during brief abstinence transiently reduced drinking on renewed access (de Guglielmo et al., 2016). Using the same drinking model, a separate study found that manipulating lateral habenula activity attenuated anxiety-like behavior after 24 hours without ethanol and reduced intake when access resumed (Kang et al., 2017). Anxiety-like behavior and elevated ethanol self-administration have also been observed several weeks after vapor-induced dependence (Valdez et al., 2002). After 28 days of abstinence from voluntary intermittent drinking, Li et al. detected increased anxiety-like behavior and greater intake on renewed access in female, but not male, Sprague-Dawley rats (Li et al., 2019). These findings suggest a possible link with our open-field findings, i.e., if anxiety-like behavior emerged during abstinence, relief from that state could have helped sustain drinking in controls. By contrast, if the putative anxiolytic-like effects observed in AAV-*Fto* rats extended to abstinence, a weaker drive to drink for relief could have contributed to their lower slopes. A recent preprint is directionally compatible with this interpretation as it reported greater alcohol intake on re-exposure after neuronal *Fto* deletion in vapor-dependent mice (Maccioni et al., 2025). Human genetic findings offer a complementary perspective as the *FTO* locus has been associated with neuroticism, a tendency to experience anxiety and other negative emotions (Widiger and Oltmanns, 2017; Cai et al., 2024; Kurrikoff et al., 2026). Importantly, mediation analyses have suggested an indirect association between *FTO* and problematic alcohol use through neuroticism (Cai et al., 2024). Thus, the assumption that amygdala FTO can modulate anxiety-like behaviors, including those that may arise during abstinence, and thereby shape drinking, warrants further investigation.

To place the ethanol findings in context, we also tested saccharin, a noncaloric sweet stimulus, and quinine, a bitter comparator, before ethanol exposure. AAV-*Fto* rats showed lower saccharin intake and preference, although only intake remained significant after correction for multiple testing. The reduction in saccharin intake was therefore evident without prior ethanol exposure or abstinence, but it was not mirrored by a detectable reduction in overall ethanol intake. However, these outcomes need not track one another: for example, stimulating a CeA neurotensin projection was found to increase consumption of both ethanol and sweet solutions in mice, whereas ablating the neurons that give rise to this projection reduced ethanol intake without detectably altering sweet-solution intake (Torruella-Suarez et al., 2020). In another circuit, deleting *Fto* from striatal D2 neurons did not detectably alter saccharin preference in a delay-discounting task (Ruud et al., 2019). Thus, our findings identify a change in sweet-solution consumption, but do not distinguish altered palatability from altered motivation to drink, which warrants further investigation.

In addition, because the human *FTO* locus has been associated with obesity (Frayling et al., 2007) and its associations with alcohol become weaker after adjustment for body mass index (Kranzler et al., 2019), we also asked whether our behavioral findings were accompanied by weight changes. However, we found no significant effect of CeA-targeted *Fto* overexpression on weight gain throughout the study. In previous studies, while ubiquitous *Fto* overexpression was found to increase body and fat mass in mice (Church et al., 2010), arcuate *Fto* overexpression was found to reduce food intake in rats without detectably changing weight gain (Tung et al., 2010). Thus, the similar weights observed in our groups do not rule out putative differences in chow intake or body composition, which would need to be examined separately in the future.

Additional limitations need to be considered when interpreting our data. First, the male-only design leaves open whether the findings extend to females. This is particularly relevant to the ethanol outcomes, given reported sex differences in voluntary drinking in rats (Priddy et al., 2017; Li et al., 2019). Second, viral *Fto* overexpression does not reproduce lifelong human genetic variation and therefore cannot address whether FTO influences these behaviors through effects earlier in development. Third, EGFP fluorescence beyond the CeA may reflect axonal labeling, as shown in prior CeA-targeted work in rats (Asok et al., 2018). Our images do not reliably distinguish labeled axons from transduced cell bodies in neighboring regions, and the manipulation was not cell-type-specific. We therefore cannot attribute the behavioral effects exclusively to the CeA or to a defined cell population. Finally, without a complementary local knockdown or measurements of RNA methylation, we cannot determine whether endogenous FTO contributes to these behaviors or whether the observed effects depend on FTO’s demethylase activity (Jia et al., 2011; Mauer et al., 2017; Wei et al., 2018).

In summary, amygdala-targeted *Fto* overexpression increased open-field center exploration without a detectable change in locomotion, consistent with a putative anxiolytic-like effect that needs validation in additional models. Moreover, although no overall group effects were detected for ethanol intake, the exploratory post-abstinence slope findings raise a question that warrants further investigation: whether amygdala FTO modulates withdrawal-related anxiety and, in turn, the motivation to drink for relief; a process that can sustain drinking in AUD (Koob and Volkow, 2016). Further studies are needed to address these questions.

## Acknowledgements & funding

This work was supported by the Swedish Research Council (Dnr. 2023-02253; P.A.M.), the Swedish Brain Foundation (FO2023-0167, FO2024-0247, FO2026-0019; P.A.M.), and the Alcohol Research Council of the Swedish Alcohol Retailing Monopoly (FO2023-0046; P.A.M.). The funding sources were not involved in the study design or the decision to submit the results for publication.

## Author contributions

MC: Methodology, Investigation, Data curation, Formal analysis, Writing – original draft, Writing – review & editing. YL: Methodology, Investigation, Writing – review & editing. AA: Methodology, Validation, Writing – review & editing. PAM: Conceptualization, Project administration, Funding acquisition, Resources, Supervision, Data curation, Formal analysis, Validation, Visualization, Writing – original draft.

## Generative AI statement

The author(s) used ChatGPT and Codex (OpenAI; GPT6-Astra and GPT6.1/6.2-Sol) to assist with manuscript drafting/editing, data preparation/checking, analysis planning and schematic illustration. AI-assisted content and illustrations were reviewed and verified by the author(s). The author(s) made all final decisions regarding the analyses and interpretation of the findings and take full responsibility for the accuracy, originality and scientific integrity of the manuscript.

