## Supplementary figures for "Amygdala-targeted *Fto* overexpression in male Wistar rats: voluntary ethanol drinking, open-field behavior, and taste preference"

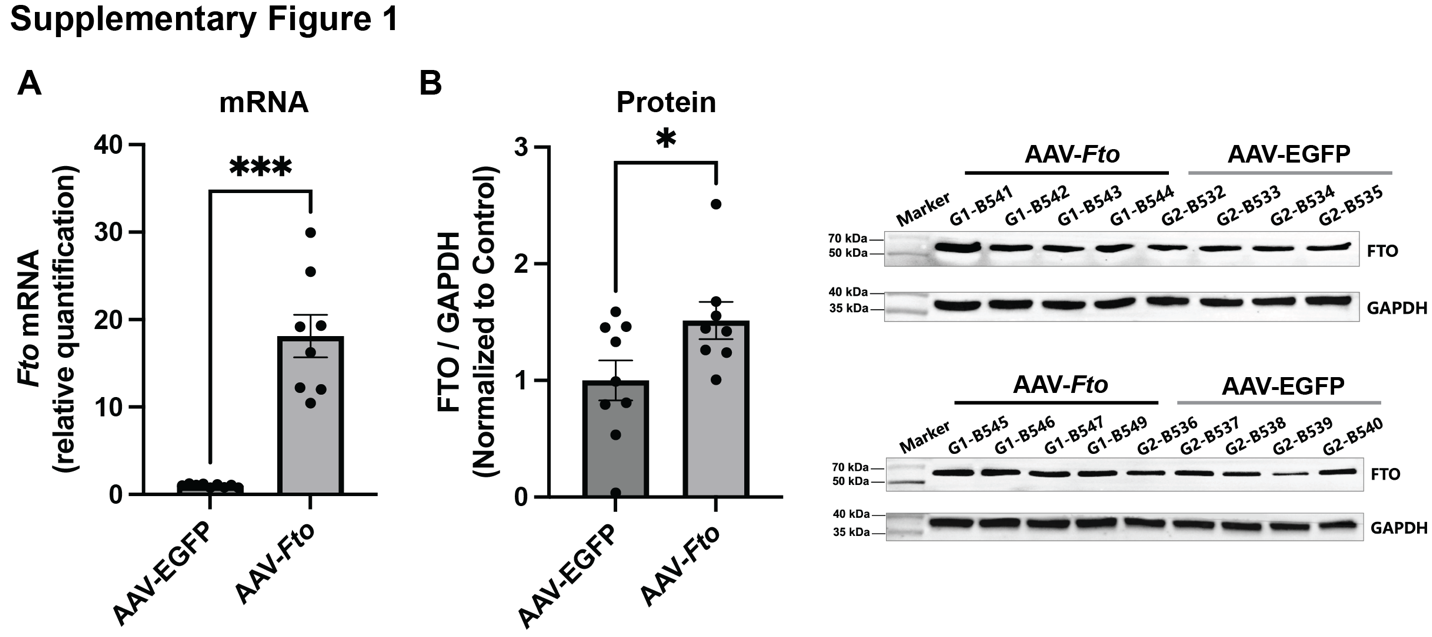

**Supplementary Figure 1. Molecular validation of amygdala-targeted FTO overexpression.**

**(A)** Relative *Fto* mRNA abundance measured by RT-qPCR, normalized to *Gapdh* and expressed relative to AAV-EGFP controls. **(B)** FTO protein abundance measured by Western blotting, normalized to GAPDH and expressed as fold change relative to the mean of the AAV-EGFP controls, which was set to 1. Corresponding FTO and GAPDH immunoblot images are shown to the right of panel B. Samples labelled G1 belong to AAV-*Fto* animals (B541-B547 and B549), whereas samples labelled G2 belong to AAV-EGFP controls (B532-B540). Tissue was collected from the right CeA following completion of behavioral testing. Bars represent means ± SEM, and individual points represent animals (AAV-*Fto*, n = 8; AAV-EGFP, n = 9). No observations were excluded. Groups were compared using two-tailed, unpaired Welch’s t-tests. ***P < 0.001; *P < 0.05.

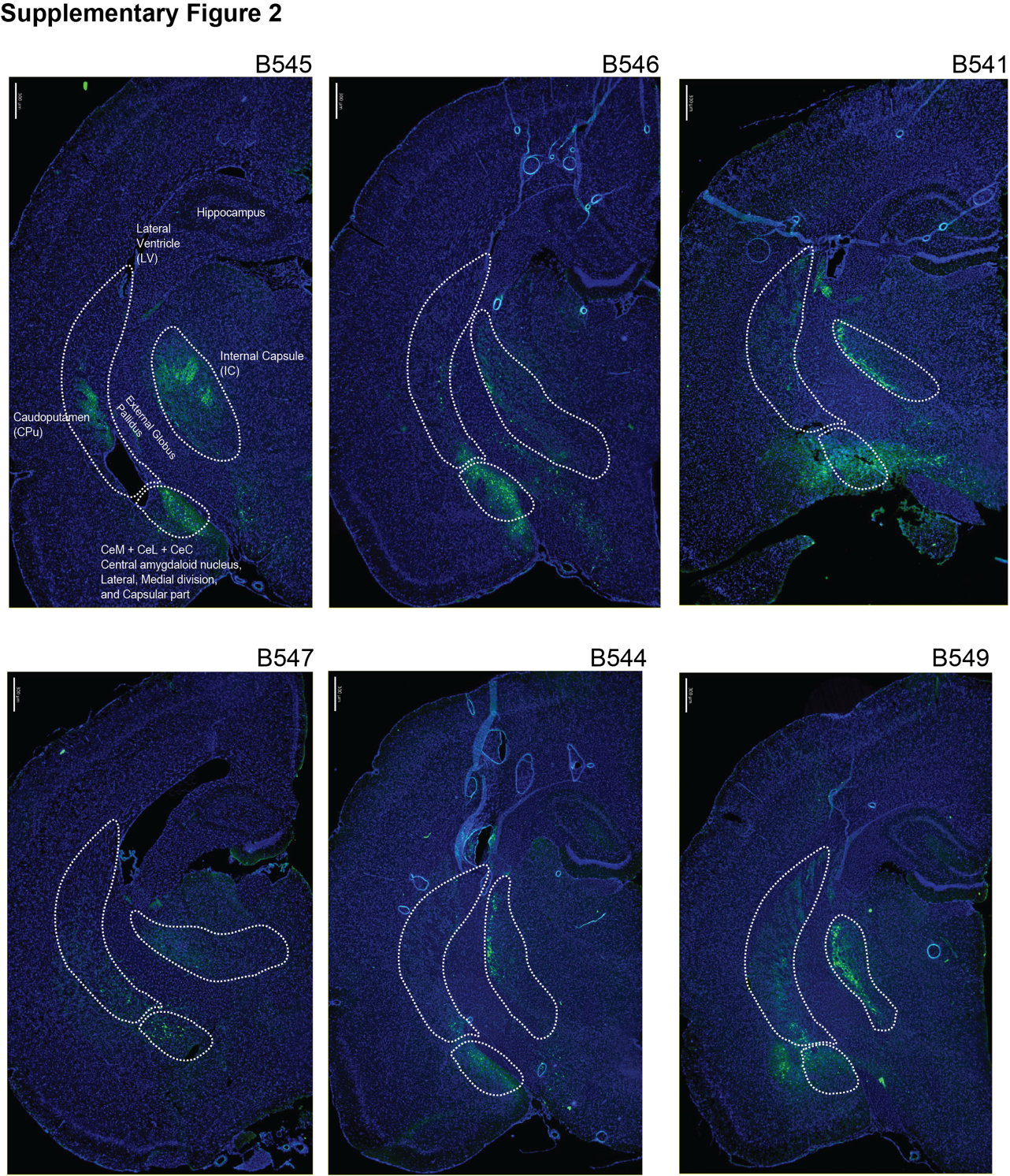

**Supplementary Figure 2. Representative images of EGFP reporter distribution following amygdala-targeted AAV-*Fto* injection.**

Merged images of EGFP fluorescence (green) and DAPI nuclear staining (blue) in coronal sections from the left hemispheres of AAV-*Fto* animals. Animal IDs are indicated above each panel. The images illustrate variability in reporter distribution, with signal visible within and beyond the region outlined as the central amygdala (CeA). Dotted outlines indicate approximate anatomical boundaries, with anatomical labels provided in the upper-left panel. CeM, CeL and CeC indicate the medial, lateral and capsular subdivisions of the central amygdala, respectively. CPu, caudoputamen; IC, internal capsule; LV, lateral ventricle. Scale bars, 300 μm.

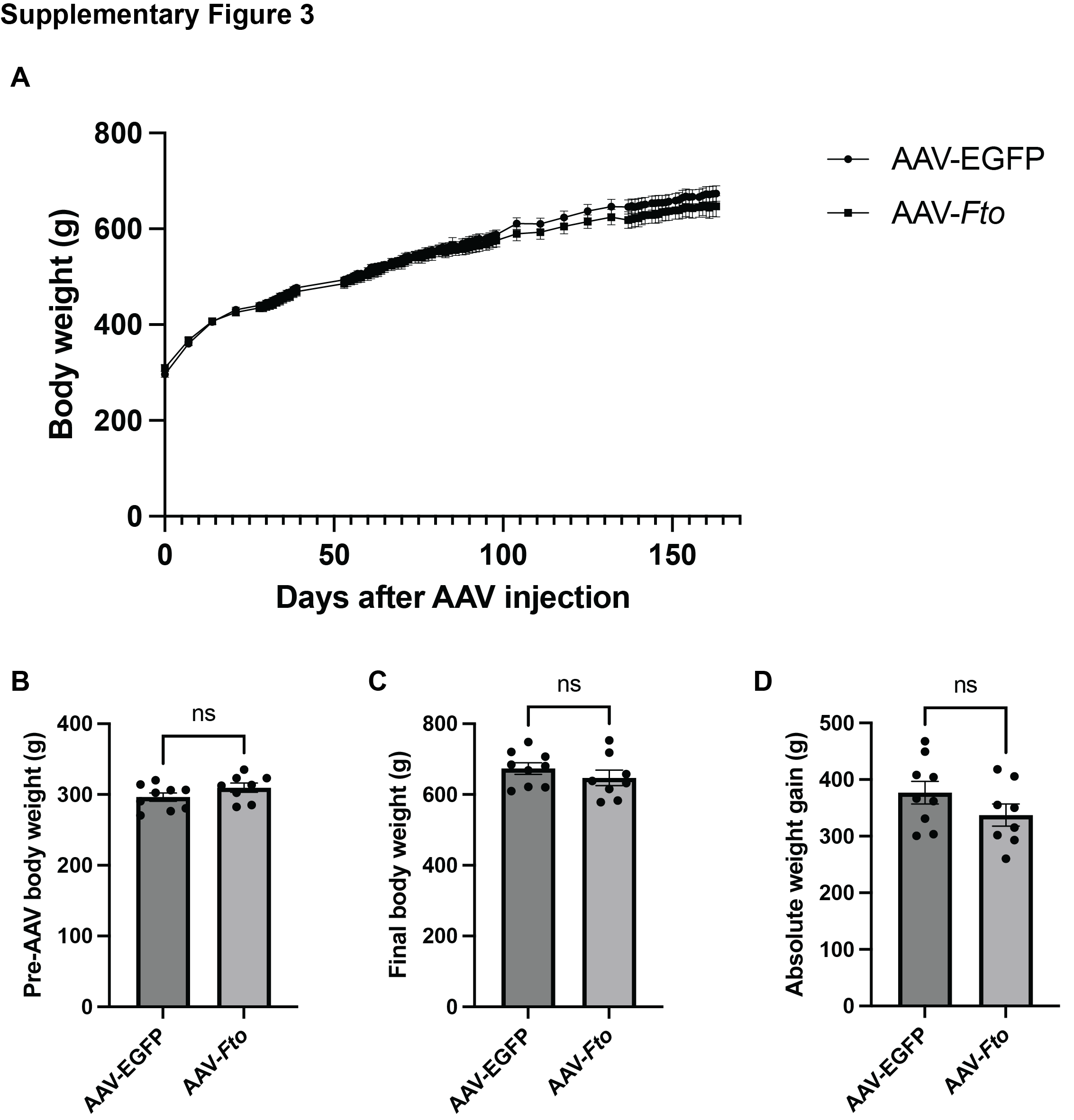

**Supplementary Figure 3. Amygdala *Fto* overexpression: no group differences in body weight.**

**(A)** Body weight throughout the experiment in AAV-EGFP controls and AAV-*Fto* animals. Time points are expressed as approximate days relative to AAV administration (D0). Two-way repeated-measures ANOVA with Geisser-Greenhouse correction identified a significant effect of time (P<0.0001), but no significant effect of vector group (P=0.4351) or time × vector group interaction (P=0.3458). **(B)** Body weight before AAV administration. **(C)** Body weight at the final recorded measurement. **(D)** Absolute weight gain, calculated for each animal as final minus pre-AAV body weight. Data are presented as mean ± SEM, with individual animals shown in **B-D** (AAV-EGFP, n=9; AAV-*Fto*, n=8). No observations were excluded. Comparisons in **B-D** were performed using two-tailed unpaired Welch’s t-tests (P=0.1519, 0.3469 and 0.1762, respectively). ns, not significant.

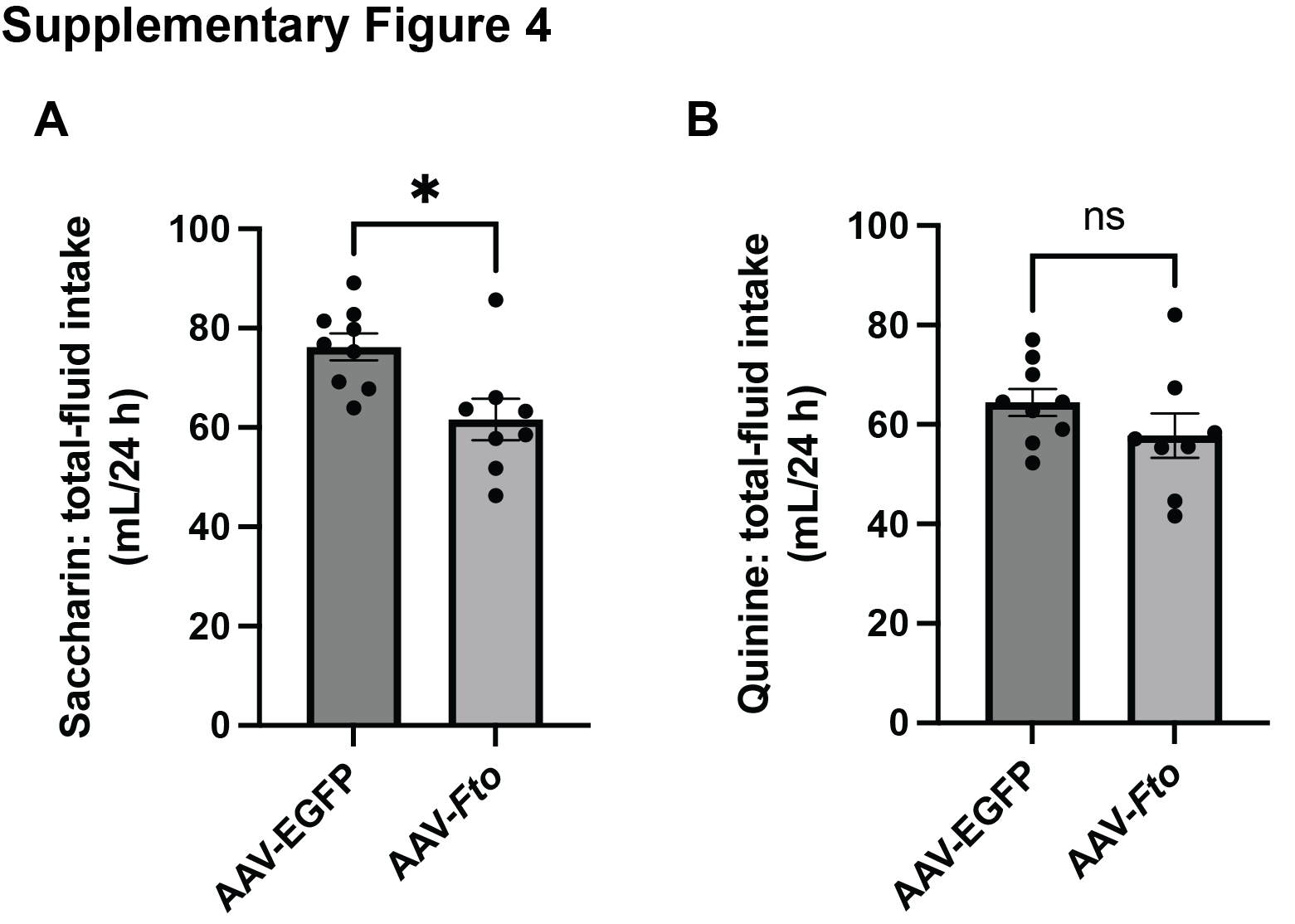

**Supplementary Figure 4. Total-fluid intake during saccharin and quinine preference testing.**

Total-fluid intake, calculated as the sum of test-solution and water intake, during **(A)** saccharin and **(B)** quinine testing in AAV-EGFP controls and AAV-*Fto* animals. Each point represents one animal’s mean daily intake across six saccharin or four quinine test days, expressed as mL/24 h. Data are presented as mean ± SEM (AAV-EGFP, n = 9; AAV-*Fto*, n = 8). No observations were excluded. Total-fluid intake was lower in AAV-*Fto* animals during saccharin testing (t(12.26) = 2.96, P = 0.0117), whereas no significant difference was detected during quinine testing (t(11.62) = 1.28, P = 0.2268). Comparisons were performed using two-tailed unpaired Welch’s t-tests. *P < 0.05; ns, not significant.

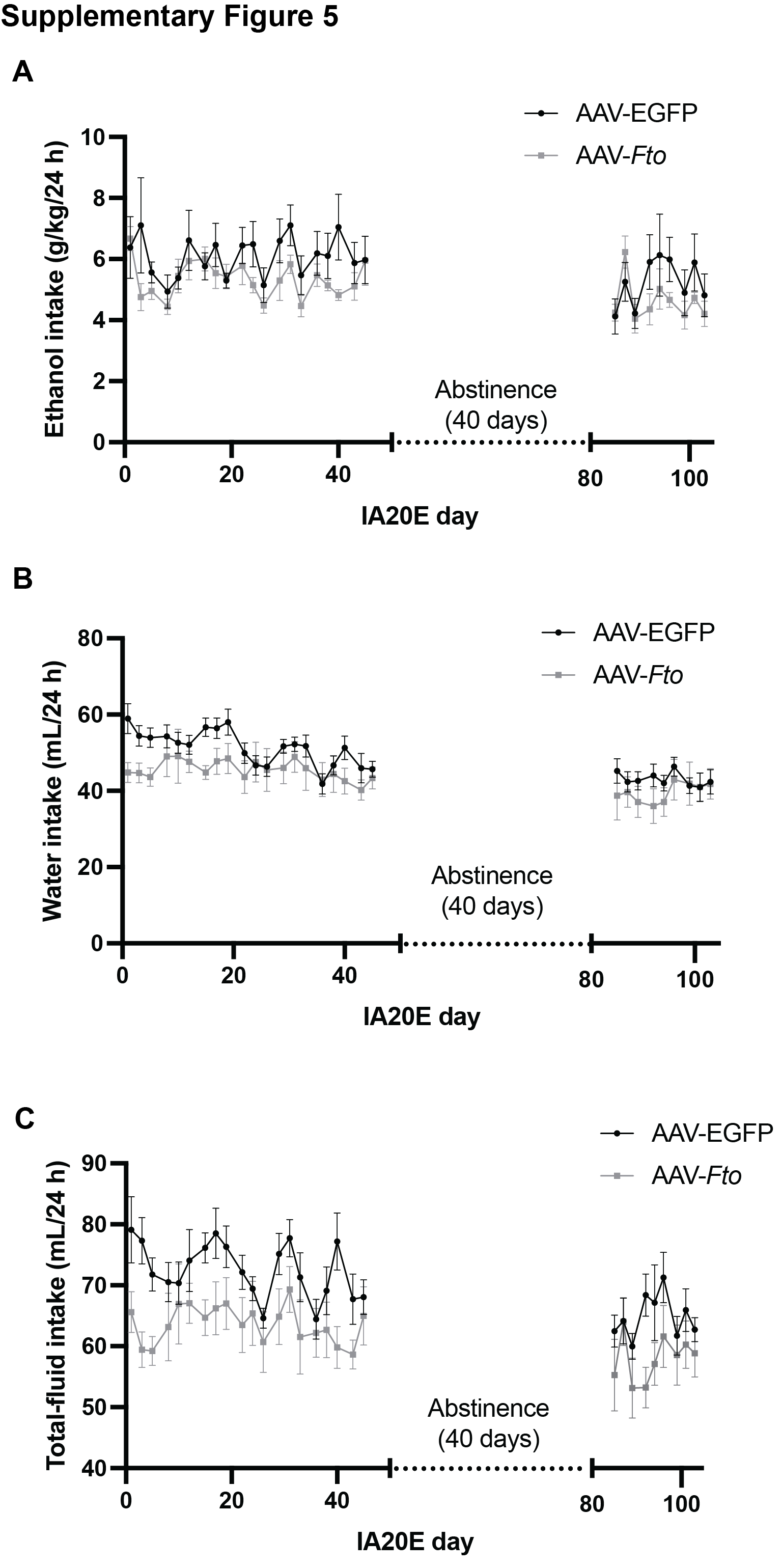

**Supplementary Figure 5. Ethanol, water and total-fluid intake during intermittent access to ethanol following amygdala-targeted *Fto* overexpression.**

**(A)** Ethanol intake, expressed as grams of ethanol per kilogram of body weight per 24 h. **(B)** Water intake and **(C)** total-fluid intake, expressed as mL/24 h. Total-fluid intake was calculated as the sum of ethanol-solution and water volumes consumed. Animals underwent 20 initial sessions of intermittent access to 20% ethanol (IA20E), followed by 40 days of abstinence and nine post-abstinence drinking sessions. During each drinking session, ethanol solution and water were available for 24 h. Approximate days from the start of IA20E are shown; dotted x-axis segments indicate abstinence and do not represent measured intake. Each symbol represents the group mean for one drinking session, with error bars indicating SEM (AAV-EGFP, n = 9 animals; AAV-*Fto*, n = 8 animals). Potential outliers were identified using ROUT (Q = 1%) applied to total-fluid intake pooled across sessions and animals separately within each vector group. Nine of 340 pre-abstinence animal-session observations (one AAV-EGFP and eight AAV-*Fto*) and two of 153 post-abstinence observations (both AAV-EGFP) were excluded. The same animal-session observations were omitted from all three outcomes. No animals were excluded from the analyses shown, and session means were calculated from the remaining observations. Each outcome was analyzed using a mixed-effects model fitted by restricted maximum likelihood, with vector group, session and their interaction as fixed effects, animal as a random effect, and Geisser-Greenhouse correction for within-animal effects. No statistically significant overall effects of vector group or vector-group-by-session interactions were detected for these outcomes.
